# Retron-mediated reversal of *mcr-1* restores colistin susceptibility in Escherichia coli

**DOI:** 10.64898/2026.12.09.770726

**Authors:** Divjot Kaur, Craig MacLean

## Abstract

Antimicrobial resistance (AMR) is a growing threat to global health, creating an urgent need for approaches that can directly reverse bacterial resistance. Here, we demonstrate that retron-mediated recombineering can directly rewrite resistance determinants within bacterial populations, providing an alternative to strategies that rely on the elimination of resistant bacteria. Unlike bactericidal genome-editing approaches, retron-mediated editing enables the progressive conversion of resistant populations through targeted genetic modification. Using the mobile colistin resistance gene (*mcr-1*) as a model target, we engineered a retron-based editing system capable of introducing targeted mutations into both chromosomal and plasmid-encoded copies of *mcr-1* in *Escherichia coli*. Retron-mediated editing rapidly reduced the frequency of colistin-resistant cells in populations carrying *mcr-1*, with editing efficiencies approaching 99% within 24 hours. We further demonstrate the horizontal transfer of an *mcr-1*-targeting retron editing system using a mobilizable plasmid, providing proof-of-principle for the dissemination of resistance-targeting editing machinery between bacterial populations. Collectively, these findings establish retron-mediated recombineering as a programmable approach for rewriting antimicrobial resistance determinants.

## Introduction

Control of infection underpins almost all modern medicine. Antibiotics are central to the treatment of bacterial infections, yet their effectiveness is increasingly undermined by the emergence of antimicrobial resistance (AMR)^1–3^. Although resistance is a natural phenomenon that predates clinical antibiotic use, its rapid expansion in the antibiotic era has outpaced the development of new drugs^4^. As resistance continues to emerge across diverse bacterial pathogens, there is an increasing need for strategies that directly target the genetic determinants underlying resistance phenotypes.

Current approaches to combat AMR have largely focused on antibiotic discovery or limiting the transmission of resistant organisms^5^. More recently, programmable DNA-editing technologies have emerged as a potential strategy to directly target and modify bacterial genomes. Systems such as CRISPR-Cas and oligonucleotide-based recombineering have demonstrated the ability to disrupt genes in controlled settings^6–9^. However, these approaches are often limited by reliance on double-stranded DNA (dsDNA) breaks, low editing efficiencies, or the need for repeated delivery of exogenous DNA, which can restrict their scalability and broader application.

An alternative strategy for tackling antimicrobial resistance is to directly modify resistance determinants within bacterial populations rather than eliminating resistant bacteria. In this approach, resistant cells are converted back into susceptible cells through targeted modification of the underlying resistance gene. Mobile resistance genes are particularly attractive targets because they are responsible for clinically important resistance phenotypes and can rapidly disseminate between bacterial hosts through horizontal gene transfer^10,11^.

Retrons are prokaryotic retroelements that undergo targeted reverse transcription to produce multicopy single-stranded DNA (msDNA)^12–14^. Originally discovered as genetic elements of unknown function, retrons have now been identified as components of bacterial defence systems^15^. The msDNA produced by retrons can be harnessed for genome editing by engineering the retron-encoded non-coding RNA (ncRNA) to include a desired sequence, such as an editing donor. This results in the generation of single-stranded DNA (ssDNA) containing a mutation of interest flanked by homologous regions to a target genomic locus. The incorporation of these ssDNA donors is facilitated by single-stranded DNA annealing proteins (SSAPs), such as CspRecT, which promote homologous recombination^16^. Editing efficiency can be further enhanced through the expression of a dominant-negative MutL variant (*mutL\**), which suppresses DNA mismatch repair and reduces the correction of introduced mutations^16,17^. When coupled with recombineering machinery, this approach enables precise genetic editing without the need for repeated delivery of exogenous DNA (Fig 1). Retron-mediated editing has previously demonstrated the integration of targeted genetic modifications and recording cellular events^18^. In these systems, retron-mediated DNA writing was used to generate selectable phenotypes, including antibiotic resistance, demonstrating that retrons can install functional genetic changes *in vivo*. More recently, this approach has been extended to enable the *in vivo* generation of diverse mutation libraries for high-throughput functional screening^19^.

**Figure 1.**
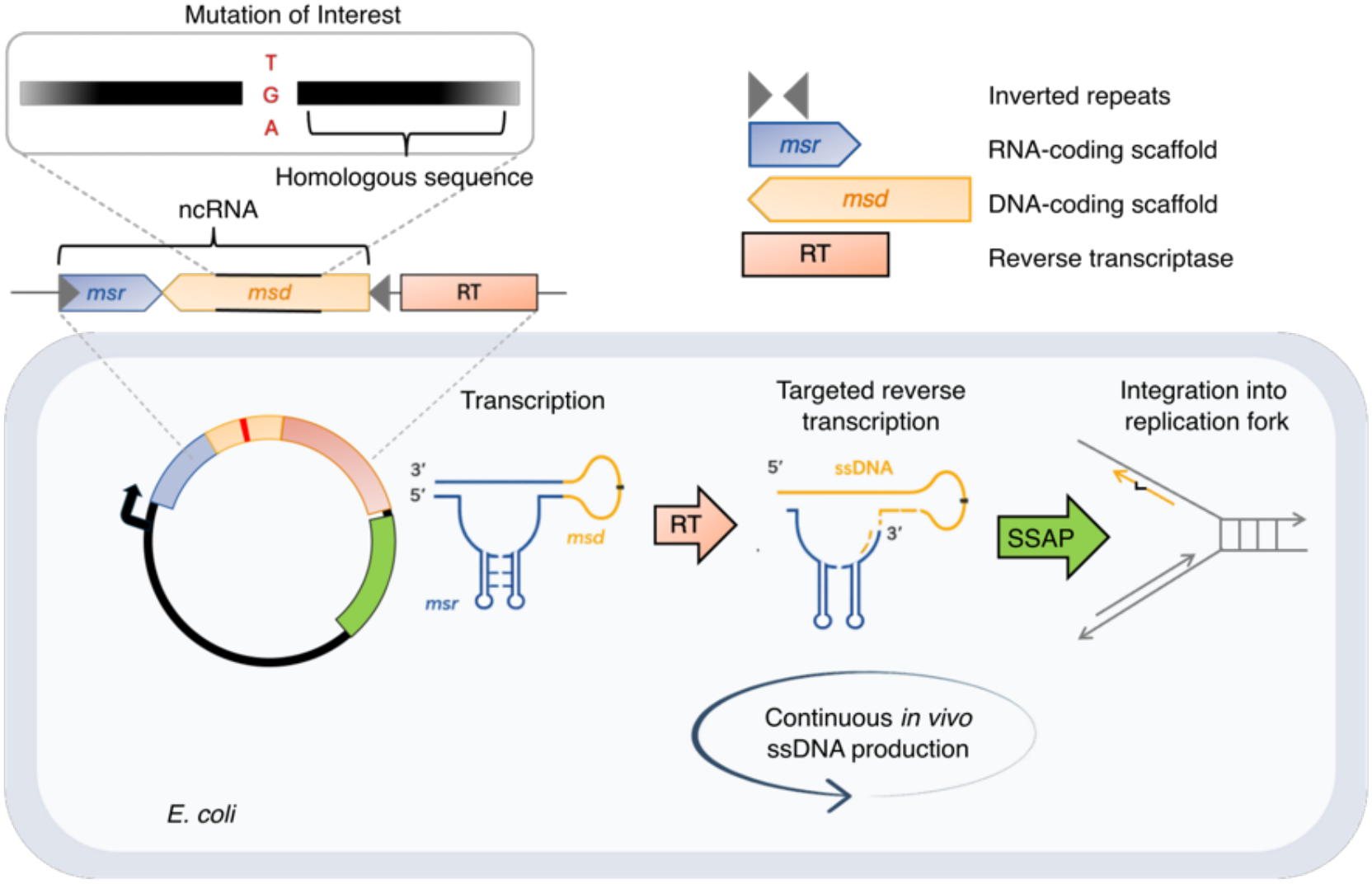
**Schematic of retron-mediated recombineering in *E. coli*** The retron cassette comprises a non-coding RNA (ncRNA) formed by the *msr* and *msd* regions, and a reverse transcriptase (RT). The *msd* region is engineered to encode a donor sequence containing a mutation of interest flanked by homologous arms complementary to a target genomic locus. Upon induction of the retron plasmid, transcription of the ncRNA occurs and RT drives targeted reverse transcription to generate multicopy single-stranded DNA (ssDNA). Continuous *in vivo* production of ssDNA provides a source of editing donors during population growth. In the presence of a single-stranded annealing protein (SSAP), the ssDNA donor is incorporated into the genome during DNA replication, enabling precise integration of the mutation at the replication fork.

Among resistance determinants of clinical concern is the mobile colistin resistance gene, *mcr-1*. Colistin is a polymyxin antibiotic that has been reintroduced into clinical practice as a last-resort treatment for infections caused by multidrug-resistant Gram-negative bacteria. While resistance to colistin was traditionally associated with chromosomal mutations^20,21^, the discovery of the plasmid-mediated resistance gene *mcr-1* in 2015 marked a significant shift in our understanding of resistance evolution^22,23^. Initially identified in *Escherichia coli* isolates from pigs, pork products, and human samples in China, *mcr-1* has since been detected globally across clinical, agricultural and environmental settings. This finding provided the first evidence that colistin resistance could be transferred horizontally via plasmids, including IncX4, facilitating its rapid dissemination between bacterial populations^22,24,25^. Given that colistin remains a last-resort treatment option, the emergence of a transferable resistance mechanism poses a serious threat to its long-term clinical use. Furthermore, recent work has shown that regulatory evolution and plasmid transfer can stabilise *mcr-1* within bacterial populations, potentially limiting the effectiveness of strategies that rely solely on reducing antibiotic use^26^.

We reasoned that if retron-mediated recombineering can introduce mutations that confer antibiotic resistance, it could similarly be used to reverse resistance-conferring genes. Here, we targeted the plasmid-mediated *mcr-1* in *E. coli*, demonstrating efficient reversal of resistance. We further show that this approach can be disseminated via horizontal transfer.

## Results

### Retron-mediated editing rapidly reduces colistin resistance in *E. coli*

To assess the efficiency of retron-mediated editing of *mcr-1*, we monitored editing over time following transformation with pDK_23, a retron editing plasmid designed to introduce inactivating mutations into *mcr-1* (Fig. 2a). Populations were sampled over 24 hours and plated on selective media to quantify total cells and unedited, colistin-resistant cells. Editing frequency was calculated from the proportion of cells retaining colistin resistance and increased rapidly across independently edited populations, approaching 100% by 24 hours (Fig. 2b). To determine whether this increase reflected selective loss of resistant cells or active editing, we quantified total and unedited cell counts over time (Fig. 2C). While total cell numbers increased substantially over 24 hours, the number of colistin-resistant cells remained relatively stable.

**Figure 2.**
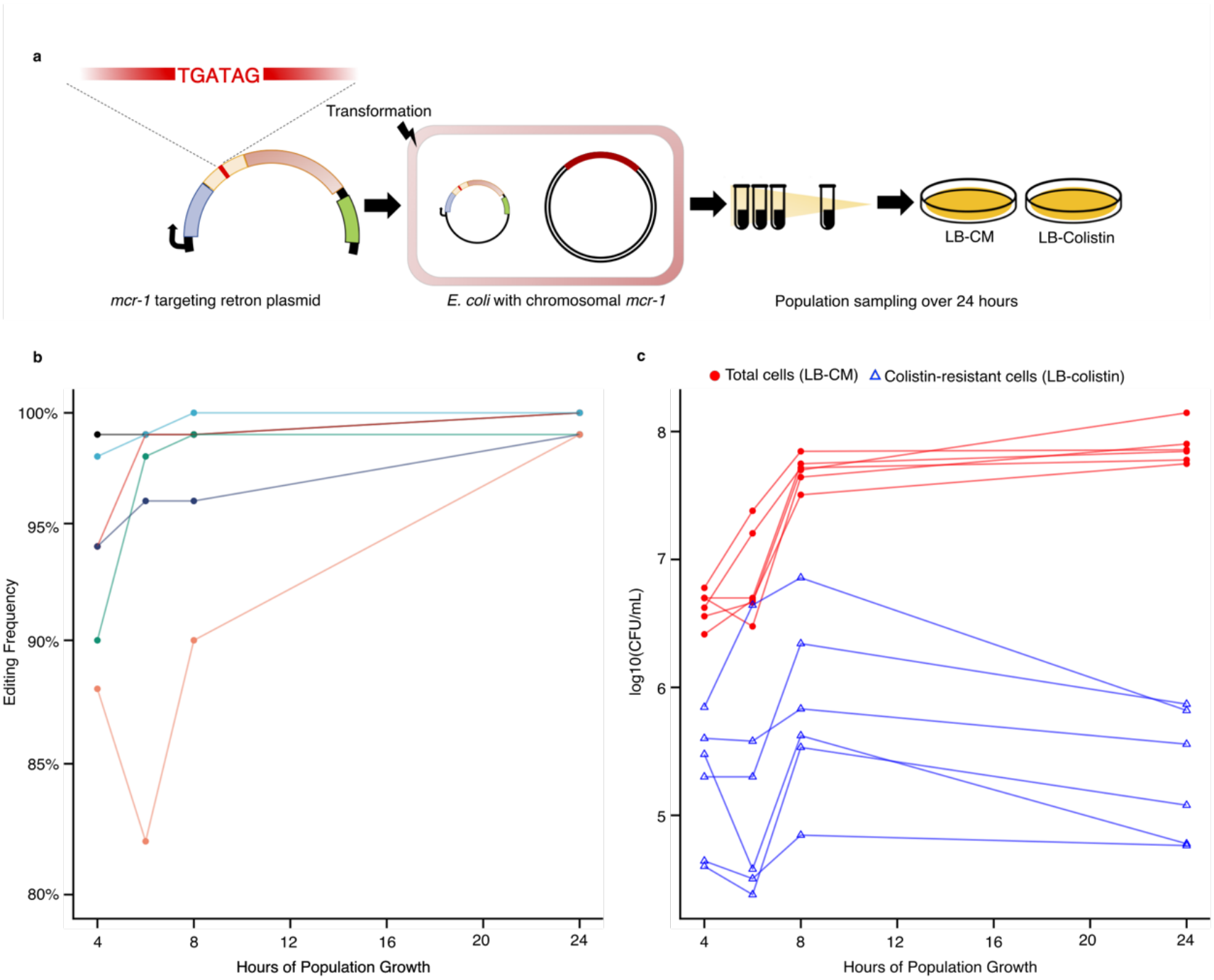
Retron-mediated editing of chromosomal *mcr-1* in *E. coli* over 24 hours. **a**, *mcr-1*-targeting retron plasmid was transformed into *E. coli* carrying chromosomal *mcr-1* by electroporation. Following induction, six independent populations were sampled over 24 hours and plated on LB-chloramphenicol (LB-CM) to determine total viable cell counts and LB-colistin to quantify colistin-resistant cells. **b**, Editing frequency was calculated as the proportion of colonies recovered on LB-colistin relative to the total number of colonies recovered on LB-chloramphenicol. Each coloured line represents one independent biological population (*n* = 6). **c,** Total cell numbers increased throughout the experiment, while the titre of colistin-resistant cells remained low, consistent with progressive editing of the resistant population.

As a result, the proportion of resistant cells declined, consistent with continuous accumulation of edited progeny rather than depletion of the unedited population. These findings suggest that retron-mediated editing occurs progressively during population expansion, with newly edited progeny arising across successive generations rather than through rapid elimination of resistant cells. This supports a model in which resistance determinants are progressively rewritten within expanding bacterial populations.

The presence of residual colistin-resistant cells at early time points in the population-level time course prompted further investigation of the earliest stages of retron-mediated editing. Individual transformant colonies were therefore analysed from the time course experiment immediately following recovery and selection (0 hours; T0) and after a further 8 hours (T8) of growth (Fig. 3). Allele-specific qPCR was performed on transformant colonies recovered directly from LB-chloramphenicol plates to determine whether edited alleles were present prior to extended growth. Edited *mcr-1* alleles were detected at both time points, indicating that edited alleles can be recovered shortly after transformation and remain stable during subsequent growth. Although the experiments presented here do not directly resolve the temporal relationship between genomic editing and the decline in phenotypic resistance observed in Fig. 2, they suggest that edited alleles may arise prior to complete loss of the resistant phenotype at the population level.

**Figure 3.**
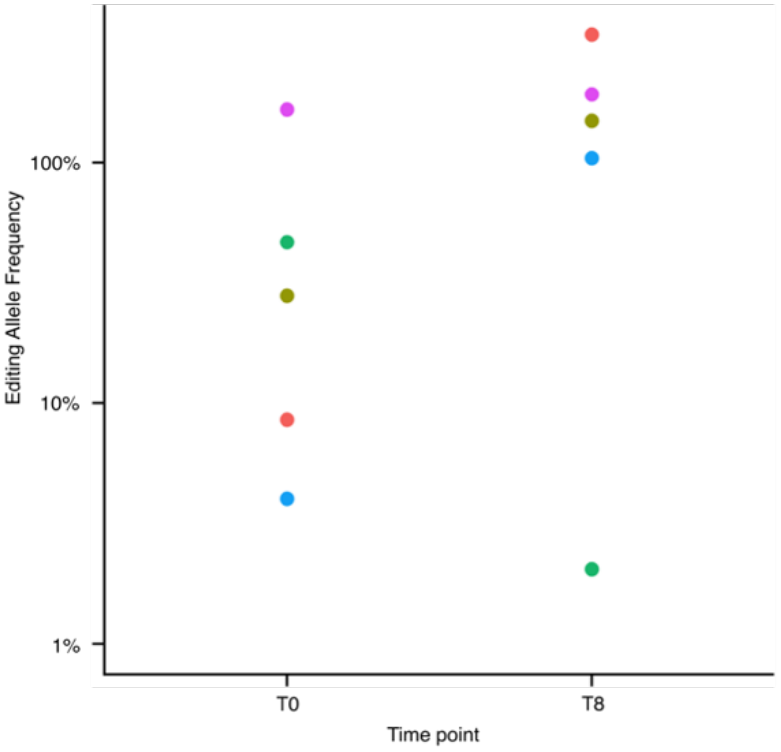
Edited *mcr-1* alleles are maintained during subsequent growth of recovered transformants. Edited *mcr-1* allele frequency for five independently recovered transformants at 0 hours (T0) and 8 hours (T8), quantified by allele-specific qPCR using edited (MUT) and total (ALL) *mcr-1* primer sets. Each colour represents an independent transformant. Values above 100% reflect minor differences in amplification efficiency and detection sensitivity between qPCR primer sets rather than editing frequencies exceeding 100%.

Given that *mcr-1* is frequently carried on conjugative plasmids, we next assessed whether retron-mediated editing could target clinically relevant plasmid-encoded resistance determinants. IncX4 plasmids are among the major vehicles responsible for the global dissemination of *mcr-1* and are generally maintained at low copy numbers. In contrast to chromosomal targets^27^, plasmid-encoded resistance determinants present a more challenging editing substrate because multiple plasmid copies may need to be inactivated within individual cells. Allele-specific qPCR demonstrated a significant increase in edited *mcr-1* alleles following induction of retron-mediated editing in *E. coli* J53 harbouring IncX4 plasmids (P = 5.26 × 10⁻³) (Fig. 4). Sanger sequencing of individual isolates confirmed the presence of the intended *mcr-1* edit (Supplementary Fig. S2). Together, these findings demonstrate that retron-mediated recombineering can target *mcr-1* carried on IncX4 plasmids.

**Figure 4.**
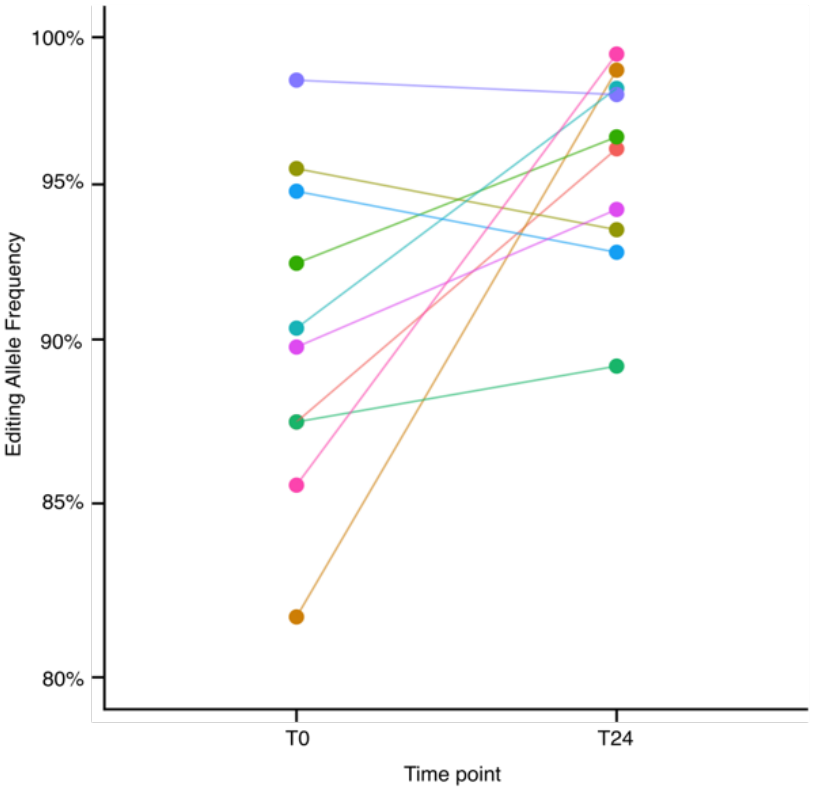
Retron-mediated editing of plasmid-encoded *mcr*-*1* carried on IncX4 plasmids. Ratio of edited (MUT) to total (ALL) *mcr*-*1* alleles for 10 independently recovered transformants at Day 0 (T0) and Day 1 (T24). Each line represents an independent transformant.

### Retron-mediated editing results in limited accumulation of background mutations

To assess the background mutational burden associated with retron-mediated editing, we performed whole-genome Illumina sequencing on edited and unedited isolates derived from populations carrying the retron plasmid, pDK_23 (Fig. S3). Edited and unedited colonies were isolated by selective plating and confirmed by Sangar sequencing. Relative to the reference strain bDK_12, edited isolates contained a mean of 6.5 mutations per genome compared with 1.5 mutations in unedited isolates and this difference was statistically significant (P = 0.0294, Wilcoxon test) (Supplementary Figure S3). Despite this increase in background mutational burden, mutations were distributed across the genome, and no evidence of systematic retron-directed off-target editing was observed. Together, these findings suggest that retron-mediated editing using *mutL\** is associated with a modest increase in background mutations while remaining largely specific to the intended *mcr-1* target locus.

### Dissemination of the editing system via mobilizable transfer

Given the ability of retrons to inactivate *mcr-1*, we tested whether this editing capability could be disseminated between bacterial populations via conjugation. As *mcr-1* is frequently associated with mobile genetic elements, delivery of retron editing systems through conjugative transfer may provide a mechanism to propagate resistance-reversing edits across bacterial communities. To test this, we engineered a mobilizable retron plasmid and assessed its ability to transfer between bacterial cells and mediate editing of chromosomal *mcr-1* following conjugation. A mobilizable retron plasmid, pDK_24, was generated by cloning the IPTG-inducible retron editing cassette together with the recombineering factors CspRecT and *mutL\** into the pSEVA121 backbone containing an origin of transfer (*oriT*). As pDK_24 lacked self-transmissible conjugation machinery, the plasmid was transformed into *E. coli* β3914 to generate the donor strain bDK_16. Conjugation experiments were subsequently performed using *E. coli* MG1655 carrying chromosomal *mcr-1* as the recipient strain (bDK_17).

Donor and recipient populations were co-cultured over five days in the presence of IPTG to induce retron-mediated editing following plasmid transfer (Fig. 5). Transconjugants were detected throughout the experiment, indicating horizontal transfer of the mobilizable retron plasmid between bacterial cells. However, transconjugant densities remained consistently low relative to donor populations, with approximately one transconjugant detected per ∼100 donor cells (Fig. 5a). Over the five-day experimental period, both donor and transconjugant densities declined significantly (transconjugants: *P* = 1.43 × 10⁻⁵; donors: *P* = 1.16 × 10⁻³), whereas recipient populations increased significantly in abundance (*P* = 2.59 × 10⁻³) (Fig. 5a).

**Figure 5.**
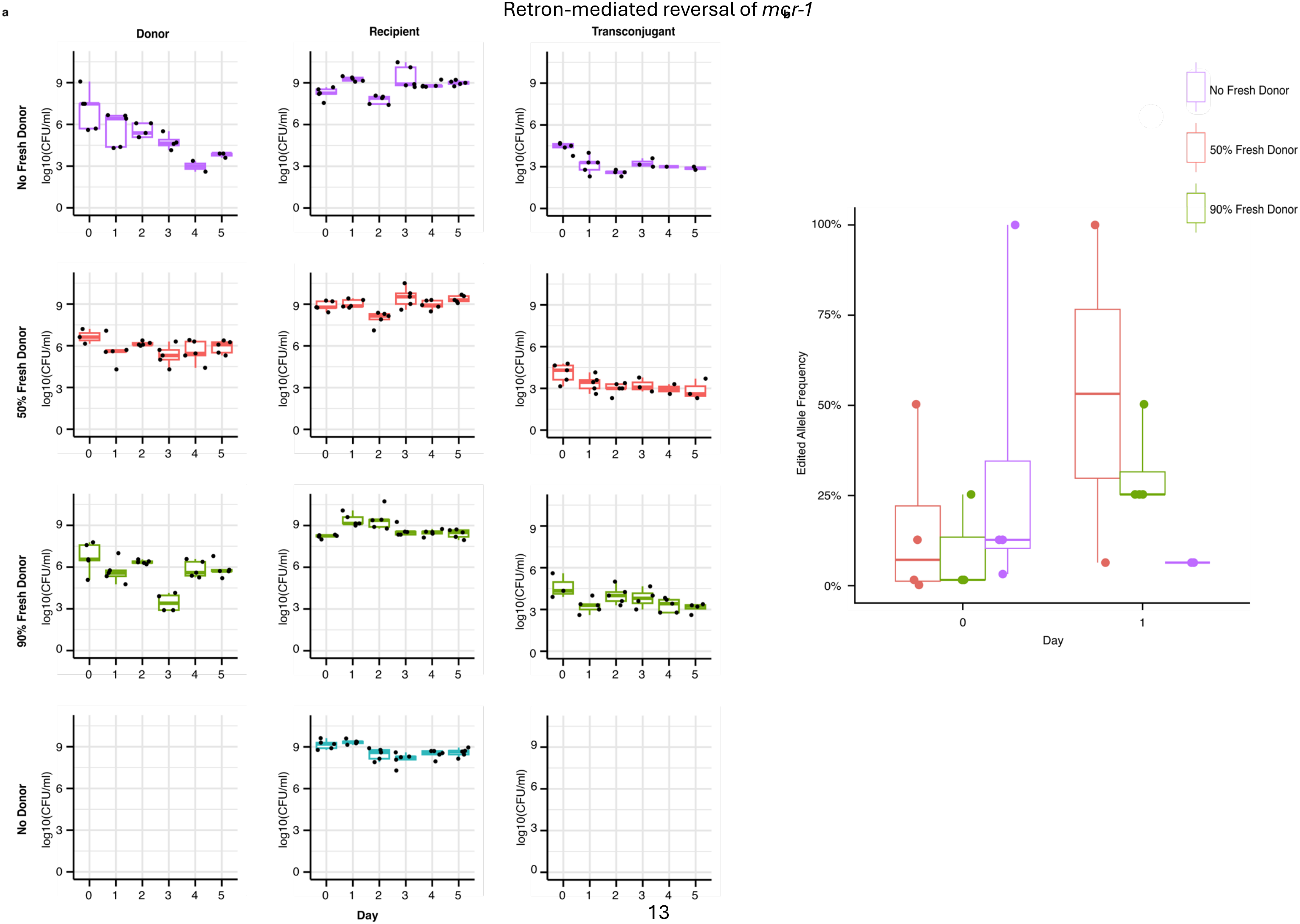
Retron-mediated editing following horizontal transfer. **a**, Population dynamics during horizontal transfer of the mobilizable retron editing plasmid. Donor (*E. coli* β3914 carrying the mobilizable retron plasmid) and recipient (*E. coli* MG1655 carrying chromosomal *mcr-1*) strains were initially mixed at a 9:1 ratio for conjugation. Following conjugation, cultures were diluted 1:100 daily into fresh LB medium containing DAP and 1 mM IPTG over five days. A total of 20 biological replicates were established, comprising five replicates for each condition: no fresh donor addition, 50% fresh donor addition, 90% fresh donor addition and a no-donor control. Donor, recipient and transconjugant populations were quantified daily by selective plating. Colony-forming units (CFU/mL) are shown for each population. **b**, Transconjugant colonies were isolated on selective agar at day 0, immediately following conjugation, and day 1. Edited allele frequency was determined by allele-specific qPCR by comparing edited *mcr-1* DNA with total *mcr-1* DNA in each transconjugant. Individual points represent individual transconjugant colonies; box plots show the distribution of edited allele frequencies for each condition.

To determine whether conjugative transfer resulted in editing of *mcr-1*, editing frequencies were quantified using allele-specific qPCR. In mixed liquid cultures, minimal consistent editing of *mcr-1* was detected across the experimental time course (Supplementary figure S4). Edited alleles were detected at low abundance and typically near the limits of qPCR detection sensitivity, suggesting limited retention or propagation of the mobilizable retron plasmid within the population.

To test the underlying ability of the editing construct, we measured the abundance of edited *mcr-1* alleles in transconjugant colonies isolated from the experiment, enriching for recipient cells that had retained the mobilizable retron plasmid. In contrast to the mixed liquid cultures, edited *mcr-1* alleles were detected in isolated transconjugants (Fig. 5b). High editing frequencies were observed in selected transconjugants between day 0 and day 1, indicating that retron-mediated editing remained functional following horizontal transfer.

## Discussion

Retron-mediated recombineering enables progressive rewriting of mobile resistance genes within bacterial populations without requiring widespread bacterial killing. This approach rapidly reduced the frequency of colistin-resistant cells in populations carrying chromosomal or plasmid-borne *mcr-1*, with editing efficiencies approaching ∼99%. Reductions in resistance frequency were not accompanied by substantial decreases in overall population density (Fig. 2). Instead, resistant populations were progressively diluted by the accumulation of edited cells during population expansion, suggesting that retron-mediated editing is associated with population growth and DNA replication dynamics. However, the relative contributions of ongoing editing and differential growth of edited and unedited cells remain unclear. While allele-specific qPCR demonstrated accumulation of edited *mcr-1* alleles over time (Fig. 3), the current experiments do not fully distinguish continuous editing from a potential fitness advantage associated with edited cells. Further work will be required to resolve the contribution of these processes to the observed population dynamics.

Unlike many CRISPR-based antimicrobial strategies, which rely on dsDNA breaks to selectively eliminate resistant bacteria, retron-mediated editing did not result in widespread depletion of bacterial populations under the conditions tested. Instead, resistance determinants were progressively rewritten within expanding populations while overall population growth was largely maintained. This distinction may have important implications for future antimicrobial editing approaches, as resistance genes can be modified without requiring elimination of the host bacterial population. In this context, retron-mediated recombineering may represent a complementary strategy to bactericidal genome-editing approaches, particularly for applications where preservation of microbial community composition is desirable.

One other advantage in the context of mobile AMR is that edited plasmids with a deactivated AMR gene may limit the acquisition of similar plasmids carrying functional AMR genes through entry exclusion and/or cellular incompatibility ^28^. For example, cells carrying an IncX4 plasmid with an edited *mcr-1* allele may exhibit reduced acquisition or maintenance of incoming IncX4 plasmids carrying functional *mcr-1*. In this way, edited plasmids may effectively occupy the plasmid niche that would otherwise be available to resistance-encoding variants, potentially limiting the re-establishment of functional resistance determinants within bacterial populations.

A key challenge for programmable bacterial editing systems is achieving high editing efficiency while minimising unintended mutational burden ^29–31^. To avoid the need for permanent mismatch repair deficiency, which would be impractical in real-world applications, retron-mediated editing was performed using a dominant-negative mutL allele (*mutL\**) to transiently increase recombineering efficiency while maintaining an otherwise repair-proficient background. Although edited isolates accumulated a modest increase in background mutations, no evidence of systematic retron-directed off-target editing was observed. The observed mutational burden may partially reflect low-level leakiness of the IPTG-inducible promoter used to control *mutL\** expression, although this was not directly investigated here. Implementation of more tightly regulated expression systems could potentially reduce unintended background mutagenesis.

Although conjugative dissemination efficiencies were relatively low under the conditions tested, these experiments establish proof-of-principle that retron-mediated editing systems targeting resistance determinates can themselves be horizontally transferred between bacterial populations. Importantly, editing remained highly efficient once the retron system was established within recipient cells, suggesting that delivery and plasmid maintenance, rather than editing efficiency itself, represent the principal bottlenecks to dissemination. As cultures were maintained without selection for the retron plasmid, plasmid loss following transfer may have further limited sustained donor production. Improving transfer efficiency and plasmid persistence, while reducing the fitness burden associated with the mobilizable retron system, may therefore increase the long-term dissemination of retron-mediated editing within bacterial communities.

Retron systems have previously been disseminated using highly optimised laboratory delivery platforms, including phage transduction and conjugation ^32^. However, the mobilizable retron system used here was designed to more closely resemble naturally disseminating resistance plasmids such as IncI2 and IncX4. Although dissemination efficiencies were therefore relatively modest, this likely provides a more biologically realistic model of how resistance-reversal systems may behave within mixed bacterial populations. In this context, restricted dissemination may additionally provide advantages by limiting uncontrolled spread of editing systems and reducing potential off-target ecological effects. The reduced persistence of donor and transconjugant populations further suggests that maintenance of the mobilizable retron system imposed a measurable fitness burden, likely associated with continuous expression of recombineering machinery and plasmid maintenance. Future optimisation of promoter regulation, plasmid architecture, and conjugation systems may therefore improve dissemination efficiency while reducing fitness-associated constraints on long-term plasmid persistence.

Given that clinically relevant resistance genes such as *mcr-1* frequently disseminate through mobile plasmids including IncI2 and IncX4 ^22,24^, future engineering of retron-mediated editing systems may enable resistance-reversal strategies that track or disseminate alongside evolving resistance elements within bacterial communities. However, achieving this will require improved understanding of plasmid persistence, horizontal transfer dynamics, and the evolutionary trajectories of resistance determinants in complex microbial environments. Further optimisation of delivery systems, editing fidelity, and long-term plasmid maintenance will likely be required before such approaches can be implemented in real-world settings such as agricultural or environmental reservoirs of antimicrobial resistance.

## Materials and Methods

### Retron plasmid design and assembly

Retron plasmids targeting *mcr-1* were designed using the Mage Oligo Design Tool (MODEST) web tool. Donor sequences were 90 nucleotides in length, comprising approximately 45 nucleotides of homology flanking the desired mutation. Donors were designed to introduce premature stop codons and frameshift mutations within *mcr-1*. The *mcr-1* donor sequence is provided in Supplementary Table S4. Donor design was performed using a modified *E. coli* K-12 MG1655 reference genome (GenBank: U00096.2) in which *lacZ* was replaced with *mcr-1* (strain bDK_12; Supplementary Table S3). The modified genome was used as the reference for donor design in MODEST. Donor sequences generated using MODEST were reverse complemented and verified *in silico* to ensure correct orientation and integration into the retron *msd* region of the plasmid backbone. The donor sequence was amplified by PCR from an IncI2 plasmid harbouring *mcr-1* and assembled into the retron plasmid backbone pFF745 (Addgene #61450), which encodes the Redβ single-stranded annealing protein (SSAP), using Gibson assembly (NEBuilder HiFi DNA Assembly Master Mix). Site-directed mutagenesis (Q5, New England Biolabs) was used to introduce the desired mutations into the donor sequence, generating the *mcr-1*-targeting retron plasmid pDK_08.

To optimise retron-mediated editing, Redβ was replaced with CspRecT, and a dominant-negative *mutL* allele (*mutL* E32K) was introduced. Both components were amplified by PCR from pORTMAGE-Ec1 (Addgene #138474) and placed under the same IPTG-inducible pLacO promoter as the retron cassette using Gibson assembly. The resulting optimised *mcr-1*-targeting retron plasmid was designated pDK_23 (Supplementary Table S2). For conjugation experiments, a mobilizable retron plasmid (pDK_24) was constructed by assembling the complete optimised retron editing machinery, comprising the retron cassette, Ec86 reverse transcriptase, CspRecT and dominant-negative *mutL* E32K, into the pSEVA121 backbone containing an origin of transfer (*oriT*) and a β-lactamase (*bla*) selection marker using Gibson assembly (Supplementary Table S2).

### Preparation of chromosomal *mcr-1* strain

A chromosomal *mcr-1* strain was generated by replacing the *lacZ* locus in *E. coli* MG1655 using λ-Red recombineering following the Datsenko and Wanner one-step knockout protocol^33^. Cells were transformed with the λ-Red recombinase expression plasmid pKD46 and grown in the presence of ampicillin (50 µg/mL) and 1 mM arabinose at 30 °C. Linear *mcr-1* DNA fragments containing 36 nt homology arms were amplified by PCR from an IncI2 plasmid and introduced by electroporation (10–100 ng DNA) into electrocompetent MG1655 cells harbouring pKD46. Transformants were recovered at 30°C and selected on LB agar supplemented with colistin (5 µg/mL). Correct integration of *mcr-1* was confirmed by colony PCR and Sanger sequencing. The helper plasmid pKD46 was subsequently cured by growth at 37 °C, generating the final strain (bDK_12; Supplementary Table S3).

### Transformation of retron plasmids

Retron plasmids were introduced into *Escherichia coli* strains by electroporation. Electrocompetent cells were prepared by growing cultures to mid-log phase (OD_600_ 0.4–0.6) at 37 °C, followed by washing in chilled 10% glycerol. Approximately 5 ng of plasmid DNA was electroporated into 50 µL of electrocompetent cells using a 1 mm cuvette (Bio-Rad Micropulser, EC1 setting). Cells were recovered in LB medium for 1 h at 37 °C with shaking and plated on LB agar supplemented with the appropriate selective antibiotic (chloramphenicol, 25 µg/mL, for pDK_23 or ampicillin, 50 µg/mL, for pDK_24) to select for transformants.

### Retron-mediated editing assay and quantification of colistin resistance

To assess retron-mediated editing of *mcr-1*, retron plasmids were introduced into either the chromosomal *mcr-1* strain (bDK_12) or *E. coli* J53 harbouring IncI2 or IncX4 plasmids. Transformants were selected on LB agar supplemented with chloramphenicol (25 µg/mL). For chromosomal editing assays, six independent transformants were inoculated into LB containing chloramphenicol (25 µg/mL) and 1 mM IPTG and grown at 37 °C with shaking. Cultures were sampled at defined time points (4, 6, 8, and 24 h). At each of these time points, cultures were serially diluted and plated on LB-chloramphenicol plates to determine total cell counts and on LB-colistin plates (5 µg/mL) to quantify unedited, colistin-resistant cells. The frequency of colistin resistance was calculated as the ratio of colony-forming units (CFU/mL) on colistin-containing plates to total CFU/mL on chloramphenicol plates.

For plasmid-based editing assays, independent transformants were inoculated into liquid-LB with chloramphenicol (25 µg/mL) grown for 24 hours to establish baseline populations (day 0; T0), followed by a 1:1000 dilution into fresh LB medium containing chloramphenicol (25 µg/mL) and 1 mM IPTG and grown for a further 24 hours (day 1; T24). The samples from the 10 independent IncX4 populations were analysed by allele-specific quantitative PCR (qPCR) at Day 0 and Day 1.

### Illumina sequencing and variant analysis

To assess the accumulation of background mutations during retron-mediated editing, edited and unedited isolates were selected from four independent populations carrying the optimised retron plasmid, pDK_23. Unedited, colistin-resistant isolates were selected on LB agar containing colistin (5 µg/mL), while putatively edited isolates were selected on LB agar containing chloramphenicol (25 µg/mL). Individual colonies were isolated, and their *mcr-1* editing status was confirmed by Sanger sequencing. Confirmed edited and unedited isolates were subsequently inoculated into the corresponding selective LB medium and grown for approximately 24 hours prior to genomic DNA extraction (Supplementary Figure S3a.).

Genomic DNA was extracted using the DNeasy Blood & Tissue Kit (Qiagen) on a QIAcube automated extraction system. DNA concentrations were measured using a Qubit fluorometer, and samples were normalised to 20 ng/µL in a final volume of 60 µL using autoclaved deionised water. Samples were submitted to the Oxford Genomics Centre for Illumina MiSeq sequencing using 300 bp paired-end reads (v3 chemistry).

Sequencing reads were quality-trimmed using Trimmomatic v0.39 with ILLUMINACLIP (2:30:10) and SLIDINGWINDOW (4:15). Variants were identified using breseq v0.34.0, incorporating Bowtie2 v2.3.5.1, with bDK_12 as the reference genome. The number of acquired mutations in edited and unedited isolates was determined from the variants identified by breseq.

### Conjugation assays

Donor (*E. coli* β3914 carrying the mobilizable retron plasmid) and recipient strains were grown overnight, washed in phosphate-buffered saline (PBS), and resuspended in LB medium. Donor and recipient cells were mixed at a 9:1 ratio and incubated overnight to allow conjugative transfer. Transconjugants were selected on LB agar supplemented with ampicillin (50 µg/mL) and rifampicin (25 µg/mL). Rifampicin was used to counter-select donor cells, while ampicillin selected for plasmid-containing transconjugants. Only the transconjugants will be resistant to both ampicillin and rifampicin.

### Retron-mediated editing following conjugation

To assess retron-mediated editing following conjugation, donor and recipient populations were co-cultured over five days. Cultures were diluted daily (1:100) into fresh LB medium containing 1 mM IPTG and DAP (3.8 µg/mL). Fresh donor cells were added at defined proportions (0%, 50% or 90%) at each passage, as indicated in Fig. 5. Each condition consisted of five independent biological replicates, alongside five no-donor controls. Donor, recipient and transconjugant populations were monitored by plating on selective media. Transconjugants were selected on LB agar containing ampicillin (50 µg/mL) and rifampicin (25 µg/mL), while donors were selected on LB agar containing ampicillin (50 µg/mL), streptomycin (75 µg/mL) and DAP (3.8 µg/mL). Recipient-derived populations were monitored on LB agar containing rifampicin (25 µg/mL).

Editing of *mcr-1* was quantified by allele-specific qPCR directly from mixed liquid cultures over the five-day experiment (Supplementary Fig. S4). To assess editing specifically within transconjugants, individual colonies were isolated from selective agar at Day 0 and Day 1 and analysed separately by allele-specific qPCR (Fig. 5b).

### Quantification of editing by qPCR

Editing of *mcr-1* was quantified by qPCR using allele-specific primers to distinguish edited (MUT) and unedited (WT) alleles, alongside a universal primer set targeting total *mcr-1* (ALL); (Supplementary Table S4). Reactions were performed using Luna Universal qPCR Master Mix (New England Biolabs). Relative abundance of edited alleles was determined using standard curves (Supplementary Fig. S1), and editing frequency was calculated as the ratio of edited *mcr-1* to total *mcr-1* signal.

## Acknowledgements

We thank Julio Diaz Caballero for performing the Illumina sequencing analysis of the eight isolates included in this study.

## Author contributions

D.K. designed and performed the experiments, analysed the data, prepared the figures and drafted the manuscript. C.M. supervised the research and contributed to manuscript preparation and revision.

## Supplementary Information

This supplementary information contains additional figures, tables, and methodological details supporting the findings presented in the main manuscript.

## Supplementary Figures

**Supplementary Figure S1.**
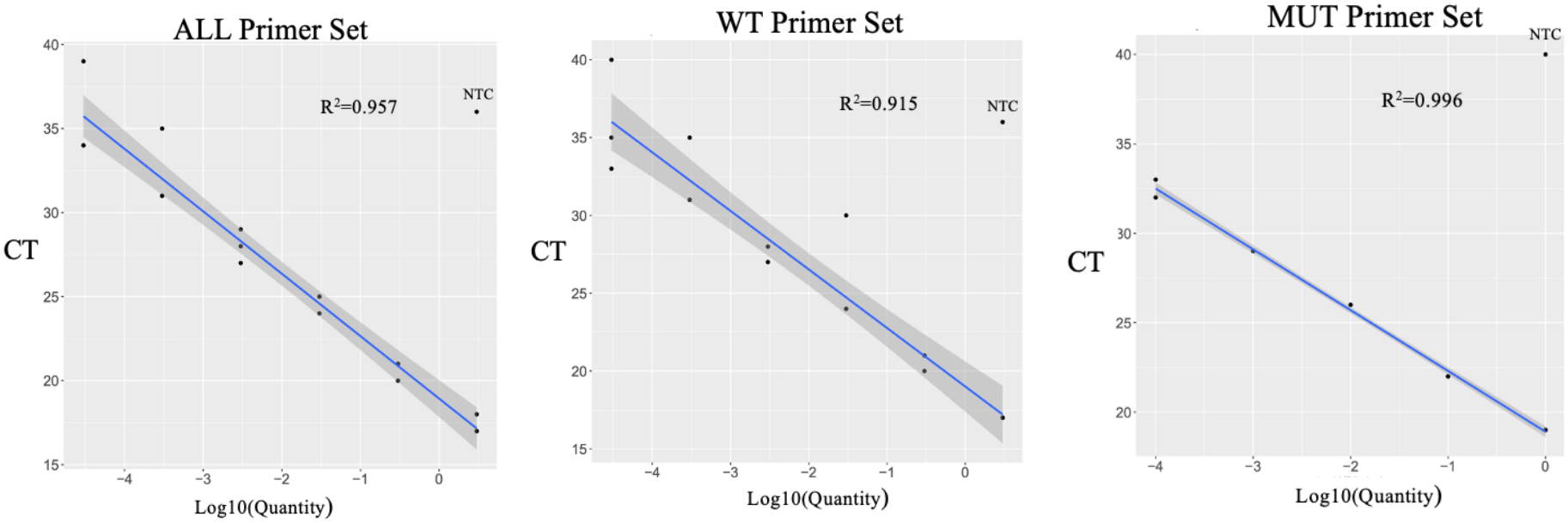
Standard curves for allele-specific qPCR assays used to quantify *mcr-1* editing. Standard curves were generated for the universal (ALL), wild-type (WT), and edited (MUT) *mcr-1* primer sets using serial dilutions of template DNA and Luna Universal qPCR Master Mix (New England Biolabs). Threshold cycle (Ct) values were plotted against the logarithm of the input DNA concentration to generate linear regression models for each primer set. The resulting standard curves were used to estimate the abundance of edited *mcr-1* (MUT), unedited *mcr-1* (WT), and total *mcr-1* (ALL) alleles in experimental samples. The coefficient of determination (R²) for each regression is shown on the corresponding plot.

**Supplementary Figure S2.**
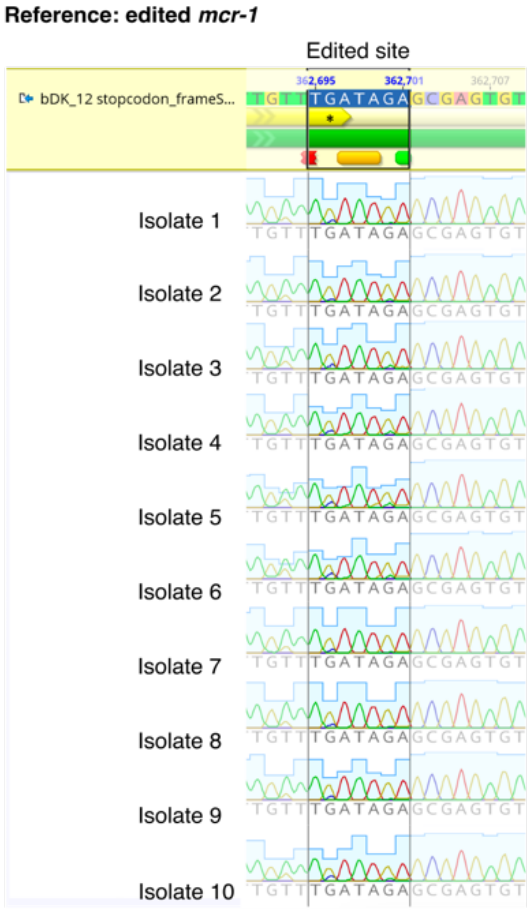
Sanger sequence validation of retron-mediated editing of IncX4. Sanger sequencing chromatograms of the *mcr-1* target region from isolates recovered after 24 hours of retron-mediated editing (Day 1; T24). Sequences are aligned to the expected donor-encoded *mcr-1* sequence, with the introduced edit indicated.

**Supplementary Figure S3.**
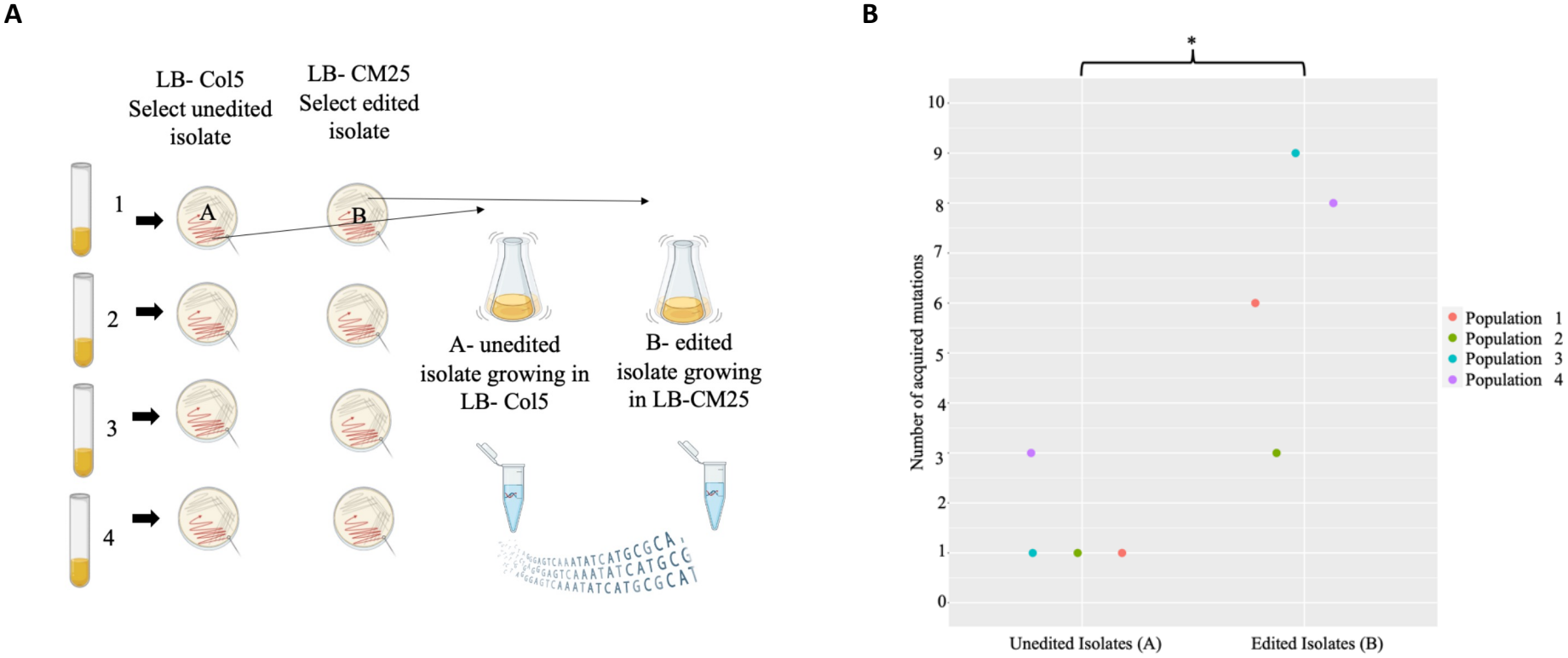
Accumulation of background mutations during retron-mediated editing a, Experimental workflow used to compare mutation accumulation in edited and unedited populations. Four independent populations carrying the optimized retron plasmid were plated on either LB-colistin (5 μg/mL) to select unedited, colistin-resistant isolates or LB-chloramphenicol (25 μg/mL) to select edited isolates. Individual colonies were inoculated into the corresponding selective liquid medium and grown for approximately 24 hours prior to genomic DNA extraction and Illumina sequencing. **b,** Number of acquired mutations identified in edited and unedited isolates from each population following whole-genome sequencing. Edited isolates accumulated significantly more mutations than corresponding unedited isolates (Wilcoxon test, P = 0.0294).

**Supplementary Fig. S4.**
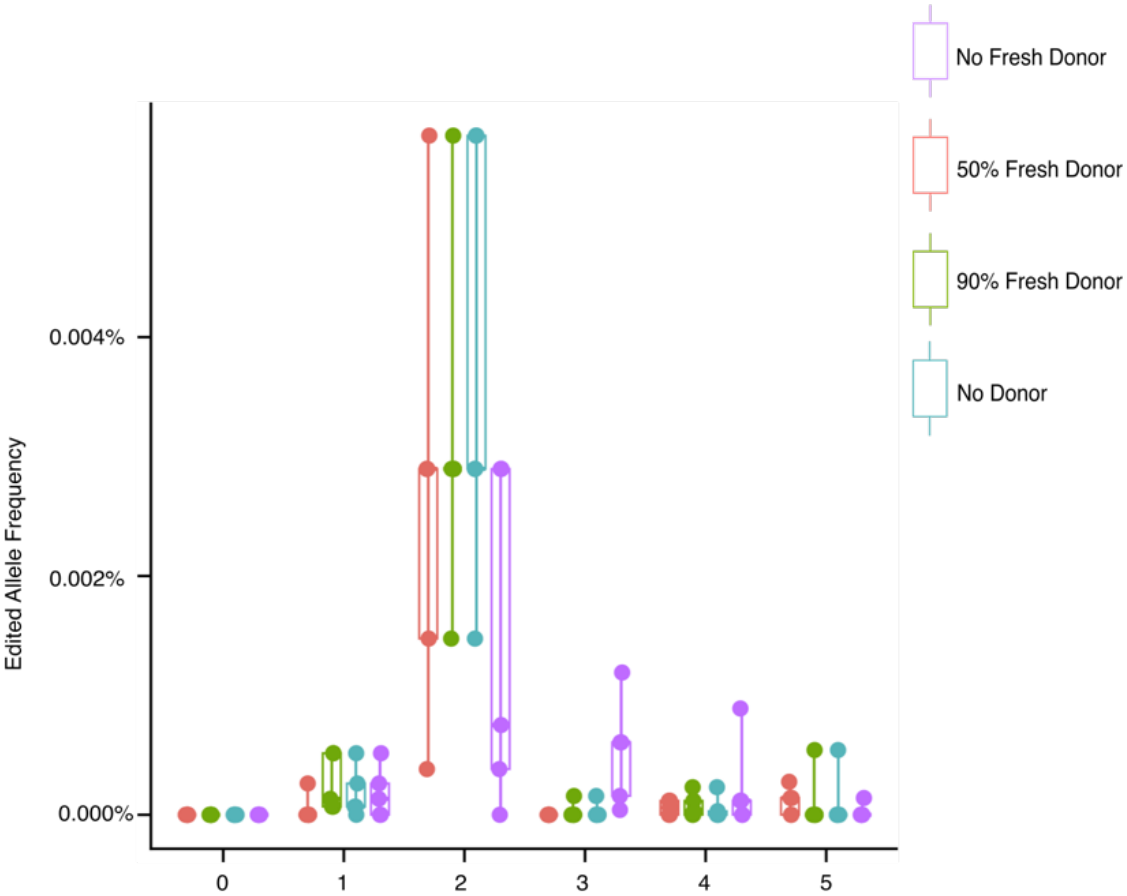
Edited *mcr-1* allele frequency during conjugative transfer of the retron editing system. Editing frequency was measured by allele-specific qPCR from liquid cultures over the course of the five-day conjugation experiment. Cultures contained no fresh donor, 50% fresh donor, 90% fresh donor, or a no-donor control, as indicated. Points represent individual biological replicates. Edited *mcr-1* alleles were detected at low frequencies across the experimental time course.

## Supplementary Tables

[Supplementary_Table_S1.xlsx]

**Supplementary Table S1.** Mutations identified by whole-genome sequencing relative to the parental strain bDK_12. Mutations identified by breseq in edited and unedited isolates from four independent populations, as described in Supplementary Figure S3. Variants present in the parental strain bDK_12 are shown in red. Isolates A correspond to unedited, colistin-resistant colonies, whereas isolates B correspond to edited isolates recovered following retron-mediated editing. Single nucleotide polymorphisms (SNPs) and insertion/deletion events (INDELs) are reported alongside their genomic positions and associated gene annotations.

**Supplementary Table S2.**
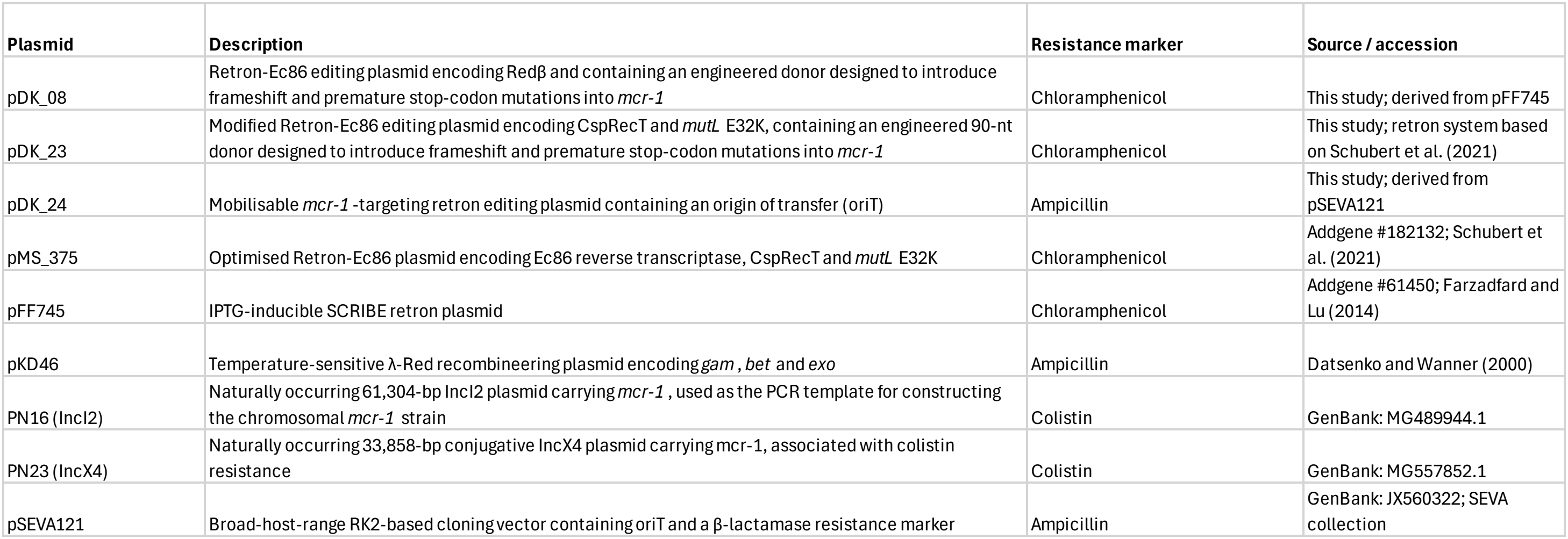
Plasmids used and constructed in this study.

**Supplementary Table S3.** Bacterial strains used in this study.

| **Strain** | **Description** | **Relevant phenotype/notes** |
|---|---|---|
| MG1655 | Escherichia coli K-12 MG1655 | Reference strain (GenBank: U00096.2) |
| bDK_12 | E. coli MG1655 carrying chromosomal *mcr-1* inserted at the lacZ locus | Colistin resistant |
| bDK_15 | E. coli K-12 derivative J53 harbouring the *mcr-1* -carrying IncX4 plasmid PN23 (GenBank: MG557852.1) | Colistin resistant |
| bDK_16 | E. coli β3914 donor strain carrying the mobilisable retron plasmid pDK_24 | Diaminopimelic acid (DAP) auxotroph; ampicillin resistant |
| bDK_17 | E. coli MG1655-derived recipient carrying chromosomal *mcr-1* and the *rpoB* 1547A>G mutation | Colistin and rifampicin resistant |

**Supplementary Table S4.**
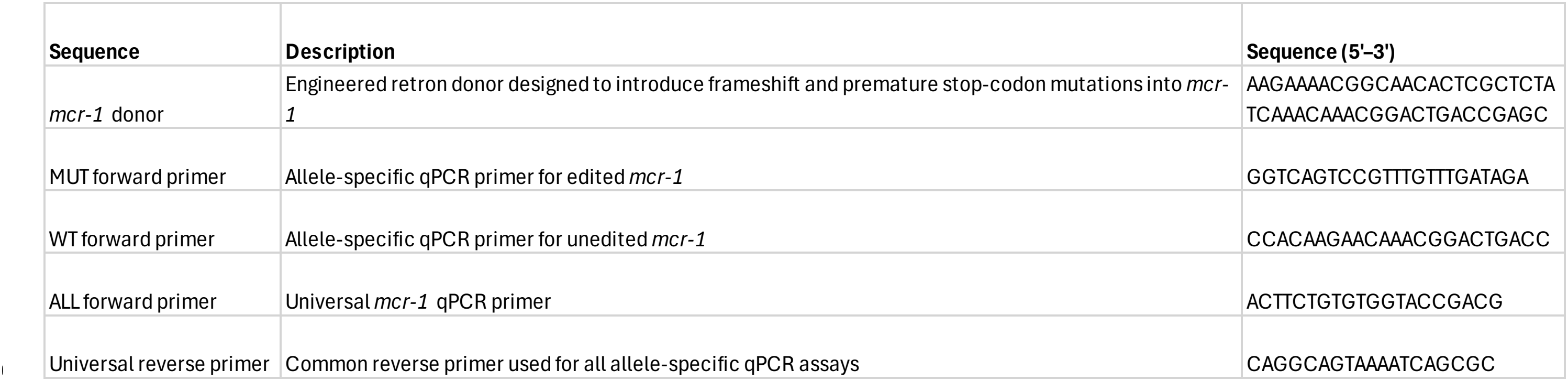
DNA sequences and oligonucleotides used in this study.

